# Environmental gradients and phylogenetic history shape variation in blue spot flank coloration in lacertid lizards

**DOI:** 10.64898/2026.12.24.776664

**Authors:** Jelter F. Bekaert, Wen-Juan Ma, Bastiaan Star, Matthew D. Shawkey, Jonathan Goldenberg

## Abstract

Understanding how environmental gradients shape phenotypic traits across large spatial scales is central to evolutionary biology, yet the relative contributions of ecology and shared ancestry remain unclear. Here, we tested how broad environmental and organismal predictors are associated with variation in blue coloration in lacertid lizards. Using 5223 georeferenced observations of 109 species from iNaturalist, we quantified blue spot expression across species and body regions and tested how elevation, habitat openness, latitude and body mass associate with it. We found that blue expression was restricted to 42% of species and concentrated on the flanks. Its occurrence increased with elevation and body mass, decreased with latitude, and the positive association with body mass became weaker in more open habitats. Despite strong phylogenetic signal in coloration, inclusion of environmental and organismal predictors reduced phylogenetic variance by 32-38% across coloration metrics, although this reduction may partly reflect phylogenetic structure in the predictors themselves. The strength and consistency of trait-environment relationships varied markedly among major lineages, with Eremiadini exhibiting multiple significant environmental associations, whereas Lacertini showed only a positive association between elevation and the number of blue spots, revealing that the degree of environmental sensitivity itself differs across radiations. Our study shows the joint roles of environmental gradients, organismal traits, and evolutionary history in shaping macroecological patterns of blue spot coloration across Lacertidae, suggesting that phylogenetic signal in coloration does not necessarily reflect inherited constraints alone.

## Introduction

Animal coloration is a multifunctional trait shaped by a wide range of ecological and evolutionary pressures (Cuthill et al. 2017). Colors mediate communication (Bok et al. 2018), predator avoidance (Postema et al. 2023), thermoregulation (Mader et al. 2022), and species recognition (Couldridge and Alexander 2002) and arise through both pigment-based and structural mechanisms (Shawkey et al. 2009). Because these color functions influence fitness in diverse ways, they often evolve rapidly and repeatedly across lineages (Goldenberg et al. 2025), providing a powerful lens into how organisms respond to their environments. Among color mechanisms, structural blues produced by coherent light scattering (Prum et al. 1998, Bagnara et al. 2007) are especially interesting because their visibility and signaling efficacy strongly depend on local conditions such as microclimate and forest cover (Badiane et al. 2022).

Environmental factors such as habitat openness, elevation, and latitude are associated with variation in temperature, seasonality, UV radiation, light availability, and predation risks, and may therefore indirectly shape the signaling environment experienced by animals (Goldenberg et al. 2025). Open habitats receive higher irradiance and broader spectral input, whereas closed habitats restrict light penetration and alter spectral composition (Endler 1993). Elevation and latitude influence both UV radiation and temperature regimes (Spehn et al. 2005, Barry and Chorley 2010). Both pigment based and structural colors are shaped by habitat and overall light conditions (Endler 1992), but structural blues produce short wavelength reflectance whose visibility should be particularly responsive to these ecological variables (Fleishman 2024). Body mass may also interact with color expression by influencing heat exchange and the costs of displaying conspicuous signals (Hagman and Forsman 2003, Goldenberg et al. 2022). For example, conspicuous coloration covaries with body size in poison frogs (Hagman and Forsman 2003), and because larger ectotherms heat and cool more slowly, they may be less constrained by the thermal consequences of conspicuous coloration (Goldenberg et al. 2022). Larger species also provide more surface area on which color patches can be displayed.

Ectotherms such as lizards provide an ideal system for studying how environmental gradients shape color evolution. Their reliance on external heat sources links coloration directly to thermoregulatory performance (Norris 1967), while their diverse signaling systems - visual (Fleishman 2024), chemical (Baeckens et al. 2017), and behavioral (Abalos et al. 2022) - create multimodal communication contexts in which selection on conspicuous coloration may either relax or intensify depending on ecological conditions. Among lizards, lacertids stand out for their striking blue lateral and ventral patches (Speybroeck et al. 2016), which vary in hue, brightness, and UV reflectance across species (Molina-Borja et al. 2006, Font et al. 2009, Pérez i de Lanuza and Font 2010, Brejcha et al. 2026), and often function in social communication, dominance, and mate choice (Ábalos 2021). Experimental work shows that UV-biased blue reflectance can signal immune performance (Kopena et al. 2020, Badiane and Font 2021) and parasite load (Megía-Palma et al. 2018), and that reducing UV reflectance diminishes male attractiveness and success in contests (Bajer et al. 2010, 2011, Bohórquez-Alonso and Molina-Borja 2014). Yet, despite this rich behavioral and physiological literature, most empirical work has focused on a small subset of well-studied species - such as *Podarcis* (Brejcha et al. 2026), *Lacerta* (Martin et al. 2015), *Gallotia* (Huyghe et al. 2005) - leaving much of the family’s ecological and evolutionary diversity unexplored. Lacertidae comprise three major lineages that occupy distinct ecological settings: Gallotiinae, restricted to southwestern Europe, northwestern Africa and the Canary Islands; Lacertini, mostly inhabiting temperate and Mediterranean regions of Eurasia and extending to East and Southeast Asia; and Eremiadini, which predominantly occur in arid and open habitats across Africa and southwestern and central Asia (Arnold et al. 2007, Vicent-Castelló et al. 2025).

At the macroecological scale, we still lack a comprehensive understanding of how blue coloration varies across the family and how its expression relates to broad environmental gradients. This gap persists largely because collecting standardized color data across dozens of species is logistically challenging using traditional field methods or alcohol-preserved museum specimens, where coloration often degrades. However, the rapid expansion of global biodiversity platforms, such as iNaturalist, now provides unprecedented access to large numbers of georeferenced images, enabling comparative analyses of color traits across entire clades.

Here, we compile a large, curated dataset of georeferenced photographs to quantify blue spot coloration (i.e. circular-shaped markings that stand out against the surrounding body coloration) in different body regions across Lacertidae and test how its expression (presence/absence) varies with elevation, habitat openness, latitude, and body mass. We selected these predictors because they capture broad environmental, geographic, and organismal dimensions frequently implicated in color evolution (Sreelatha et al. 2025, Goldenberg et al. 2025). Elevation and latitude integrate multiple environmental conditions, including variation in temperature, irradiance, and seasonality, whereas habitat openness reflects local visual and thermal environments. We also assess whether these ecological relationships differ among major lacertid lineages, which occupy distinct ecological settings that may influence trait-environment associations (Vicent-Castelló et al. 2025). Because blue spot coloration in lacertids has frequently been linked to social communication and shows environmental sensitivity, we predict that blue spot expression will vary systematically along environmental gradients. Specifically, we predict greater blue spot expression at higher elevations because i) environmental variation in light conditions and visual backgrounds can influence the expression and evolution of conspicuous coloration (Endler 1993, Stuart-Fox and Ord 2004) and ii) higher elevations are frequently associated with more open habitats that further modify visual environments (Zou et al. 2023). We further predict greater blue spot expression in more open habitats, where higher irradiance can enhance signal efficacy (Endler 1993), at lower latitudes, which are characterized by higher irradiance and warmer temperatures (Barry and Chorley 2010), and in larger species, which may be less thermally constrained and have more surface area available for signaling (Hagman and Forsman 2003, Goldenberg et al. 2022).

## Material and methods

### Species and images collection

To investigate the ecological predictors of blue spot coloration in lacertid lizards, we sourced images from iNaturalist. All images were screened for taxonomic accuracy, native distribution (Eurasia and Africa; (Vicent-Castelló et al. 2025)), anatomical clarity, and suitability (i.e. examined body region clearly visible) for quantitative color extraction.

We began by surveying all Lacertidae species represented on iNaturalist (accessed October 20, 2024). Of the 385 species (The Reptile Database (Uetz et al. 2021); http://www.reptile-database.org, accessed January 20, 2024) 297 had at least one photographic observation. To ensure adequate within-species sampling for individual-level analyses, and to maximize phylogenetic breadth, we retained only species with at least 50 research-grade observations, i.e. "verifiable" observations that have been community-vetted to a species-level identification. We also excluded species listed as threatened or endangered on IUCN Red List as geolocation data are obscured. Similarly, observations lacking coordinates or with spatial uncertainty >2500 m were further excluded to avoid unprecise geolocations. To avoid pseudo-replications, we treated observations from the same photographer taken at the same location and within a short time interval (i.e. within 3 weeks) as potential duplicates, and only the first such observation was retained.

To minimize effects of possible ontogenetic color shifts and stress-induced color changes, we included only adult individuals photographed under natural conditions. Sex-specific information was not recorded because iNaturalist observations rarely provide reliable morphological cues for sex determination. While males often display blue coloration as a nuptial or sexual signal to indicate quality, dominance, or to attract mates (Bajer et al. 2011), it can appear in females as well, albeit typically in a more muted or restricted manner (Speybroeck et al. 2016). As a result, all individuals were pooled irrespective of sex, and our analyses reflect species-level patterns of blue coloration rather than sex-specific variation. Moreover, as coloration may be modular on different body regions (Smith et al. 2016, Goldenberg et al. 2021), we quantified blue spot expression across four body regions: dorsum, lateral flank, head, and tail as defined in Speybroeck et al. (2016) and Žagar et al. (2012) - see Figure 1 and Table S1 for an illustration of how these regions were delineated and for their definitions, respectively. Lateral and outer ventral scale (OVS) spots were grouped under the functional category “flank”, as both surfaces often form a single functional signaling surface during lateral displays (Pérez i de Lanuza et al. 2014, Brejcha et al. 2026). We did not analyze the ventrum due to limited photographic coverage of this body region.

**Figure 1.**
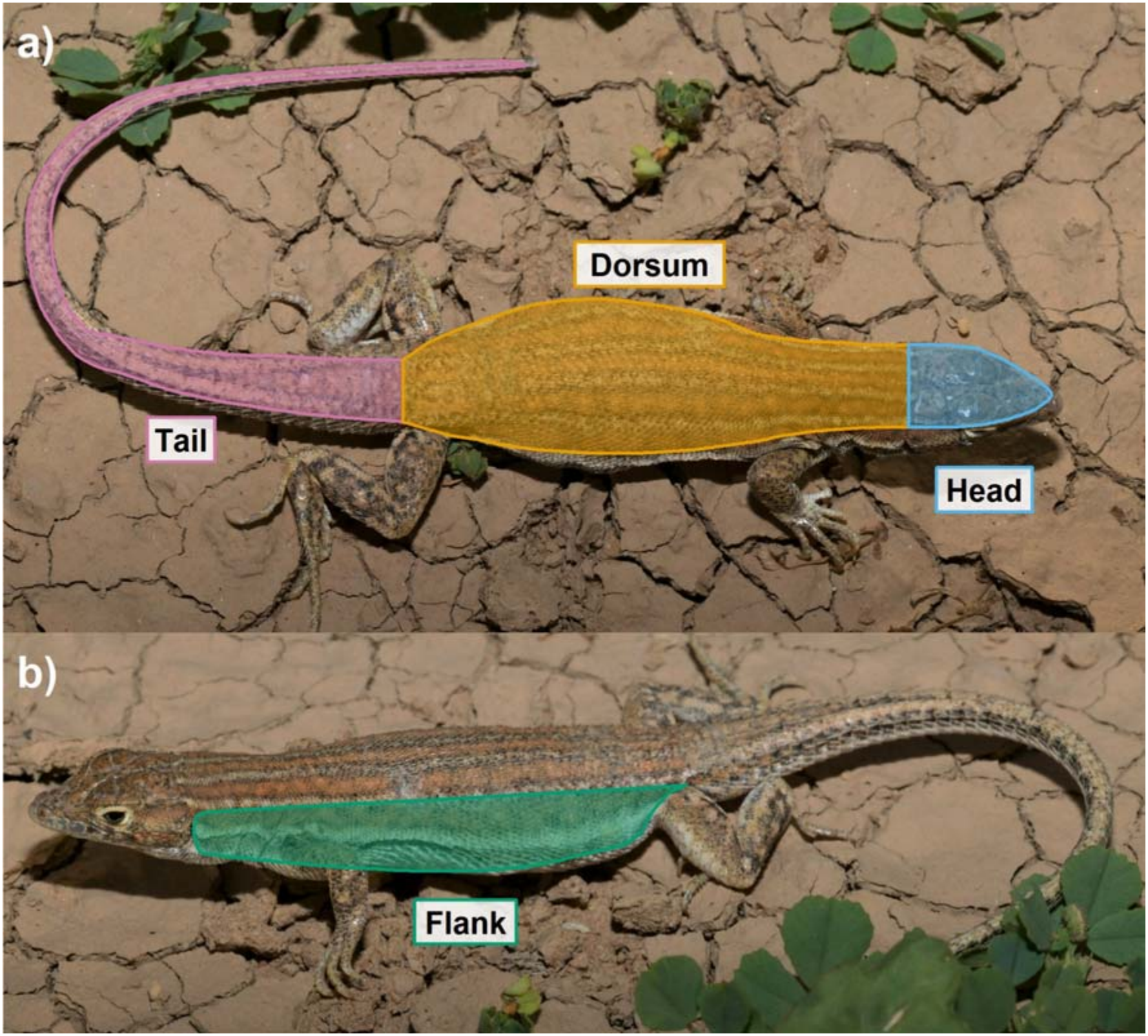
Body regions in which blue spot expression was quantified, illustrated on an adult *Acanthodactylus opheodurus*. **a)** Dorsal view showing the head, dorsum, and tail. **b)** Lateral view showing the flank, which also includes the outer ventral scales visible from the side. Definitions of all body regions are given in Table S1. Photographs: CC0 m_burger (iNaturalist observation 198986889).

This filtering yielded an individual-level dataset comprising 5,223 photographic observations representing 109 species (mean per species: x̄ = 47.92 ± 5.77 SD), spanning the three major lacertid lineages: Lacertini (n = 56 species), Eremiadini (n = 46), and Gallotiinae (n = 7; lineage assignment following Arnold et al. 2007). Because many observations contained multiple anatomical views, each body region was analyzed separately, resulting in 12,368 region-specific observations distributed across the dorsum (*n* = 3,548), flank (*n* = 3,419), head (*n* = 3,537), and tail (*n* = 1,864). All images with their associated observation ID, date, time, photographer, and the direct image URL are provided in our repository.

### Blue spot expression quantification

For each body region, we quantified blue coloration using two complementary metrics: (1) the number of blue spots, representing the number of discrete blue spots within a given body region, and (2) the percentage area covered by blue spots, reflecting the extent of blue coloration within that region. Together, these metrics capture distinct dimensions of blue spot expression - spot abundance (how many modules are expressed) and spot coverage (how much blue is displayed) - which may respond differently to environmental and organismal correlates.

To objectively quantify the two blue-spot metrics, we developed a custom ImageJ macro (*BlueSpot_Macro_v.01*). The macro guides the user through a semi-automated workflow in which each image is opened, the relevant body regions (dorsum, flank, head, tail) are manually delineated, and the area of each region is automatically measured (Figure S1). Within each selected region, the user identifies all visible blue spots, which are individually outlined and quantified. For every region, the macro calculates (1) the total number of blue spots, and (2) the percentage of the region covered by blue. All measurements are automatically compiled into a standardized results table, producing one row per body region per individual. A more detailed description of the macro and its implementation is provided within our Supplementary Information. To assess repeatability, 200 images were independently rescored by a second observer ([*anonymized*]). As repeatability was high for both spot number (Pearson’s *r* = 0.99) and spot area (*r* = 0.97), only one observer ([*anonymized*]) quantified blue coloration for the full dataset. This workflow ensures consistent, reproducible extraction of both pattern-based (spot number) and area-based (spot coverage) coloration metrics across the full dataset. Unlike studies estimating spectral properties from photographs, we quantified the presence and extent of discrete blue markings, traits that are less sensitive to variation in camera settings, illumination conditions, and color calibration. Furthermore, the blue spot phenotype quantified here should be regarded as a visually defined category rather than a single spectrally characterized trait. Because such variation cannot be resolved from photographs alone, our analyses necessarily combine spectrally distinct forms of blue spot coloration into a broader phenotypic category.

### Dataset assembly

We selected four predictor variables - habitat openness, body mass, latitude, and elevation – because they capture broad environmental, geographic, and organismal gradients that have previously been linked to variation in coloration in lizards (Badiane and Font 2021, Goldenberg et al. 2023, 2025). Habitat openness regulates both thermal conditions and the amount of ambient light penetrating the vegetation layers, thereby shaping opportunities and constraints for thermoregulation, concealment, and visual signaling (Endler 1993). Following Goldenberg et al. (2025), we assigned each species to one of the three habitat categories (Open, Semi-open, Closed) based on IUCN and literature habitat descriptions, reflecting distinct light environments and thermal regimes.

Body mass modulates heat exchange between an organism and its environment and is tightly coupled to surface-area to volume ratios. Because the visibility and chromatic properties of blue coloration can be temperature-sensitive (Stephenson et al. 2017, Robinson and Gifford 2018), larger and smaller species may face different physiological constraints on the extent and distribution of blue ornamentation (Badiane and Font 2021). We therefore incorporated species-level body mass data (log-transformed g) from Feldman et al. (Feldman et al. 2016).

Latitudinal distribution captures broad-scale geographic gradients associated with variation in solar radiation, UV exposure, and temperature. For each individual, we extracted latitude (decimal degree) directly from the associated iNaturalist observation. Because our observations span both hemispheres, we used absolute latitude (i.e. distance from the equator, irrespective of hemisphere) in all analyses.

Elevation data (m) was obtained using the *elevatr* package (Hollister 2025), allowing us to capture broad environmental gradients associated with variation in temperature, atmospheric clarity, and UV radiation.

We did not include a mainland-island classification - Mediterranean island lacertids are well known for their striking blue coloration (Raia et al. 2010) - because insularity is not itself a selective force; rather, it is associated with a range of ecological conditions, such as differences in temperature, irradiance, habitat structure, and potential predation regimes, some of which may be partially reflected by the environmental variables included in our models.

All ecological variables were merged with the image-derived dataset. After excluding individuals with missing metadata and matching the data to the ultrametric, time-calibrated, genetic-based phylogenetic tree of Title et al. (Title et al. 2024), the final dataset comprised 3,089 individuals from 97 species.

### Association between ecological variables and blue spot expression

We initially examined how blue spot expression is expressed across the four body regions to identify the anatomical regions most commonly associated with blue spot coloration. We then provided a descriptive overview and an ecological context of the geographic distribution of blue spot coloration across Lacertidae by mapping both coloration metrics across the native range of the family and visualizing them alongside global biome classifications and lineage distributions. These visualizations were intended to place the subsequent comparative analyses within a broader geographic and ecological context. Spatial representations were produced using the spatial data of Olson et al. (2001) in *ggplot* (Wickham 2009) and *plotbiomes* (Stefan and Levin 2023).

Although ancestral state reconstructions can in principle be performed with incomplete taxon sampling, we did not perform them to infer the evolutionary origin or number of transitions in blue spot coloration. Our dataset includes 26% of currently recognized lacertid taxa. Model-based phylogenetic comparative methods can be relatively robust to incomplete sampling when missing taxa are not strongly trait-dependent (Marcondes 2019), even under sparse sampling in some simulated scenarios. However, ancestral state estimates depend directly on the distribution of observed character states across sampled lineages and can be sensitive to taxon sampling and tree topology, particularly for deeper nodes (Salisbury and Kim 2001), as well as to assumptions about the underlying model of trait evolution (Revell 2025). We therefore chose not to infer specific ancestral states or numbers of gains and losses, which would introduce additional uncertainty beyond the aims of the study, and instead focus on the phylogenetic and environmental correlates of variation among extant species. Accordingly, the ancestral states displayed in Figure 2 were estimated only to facilitate the visualization of blue spot expression across the tree and were not interpreted biologically.

**Figure 2.**
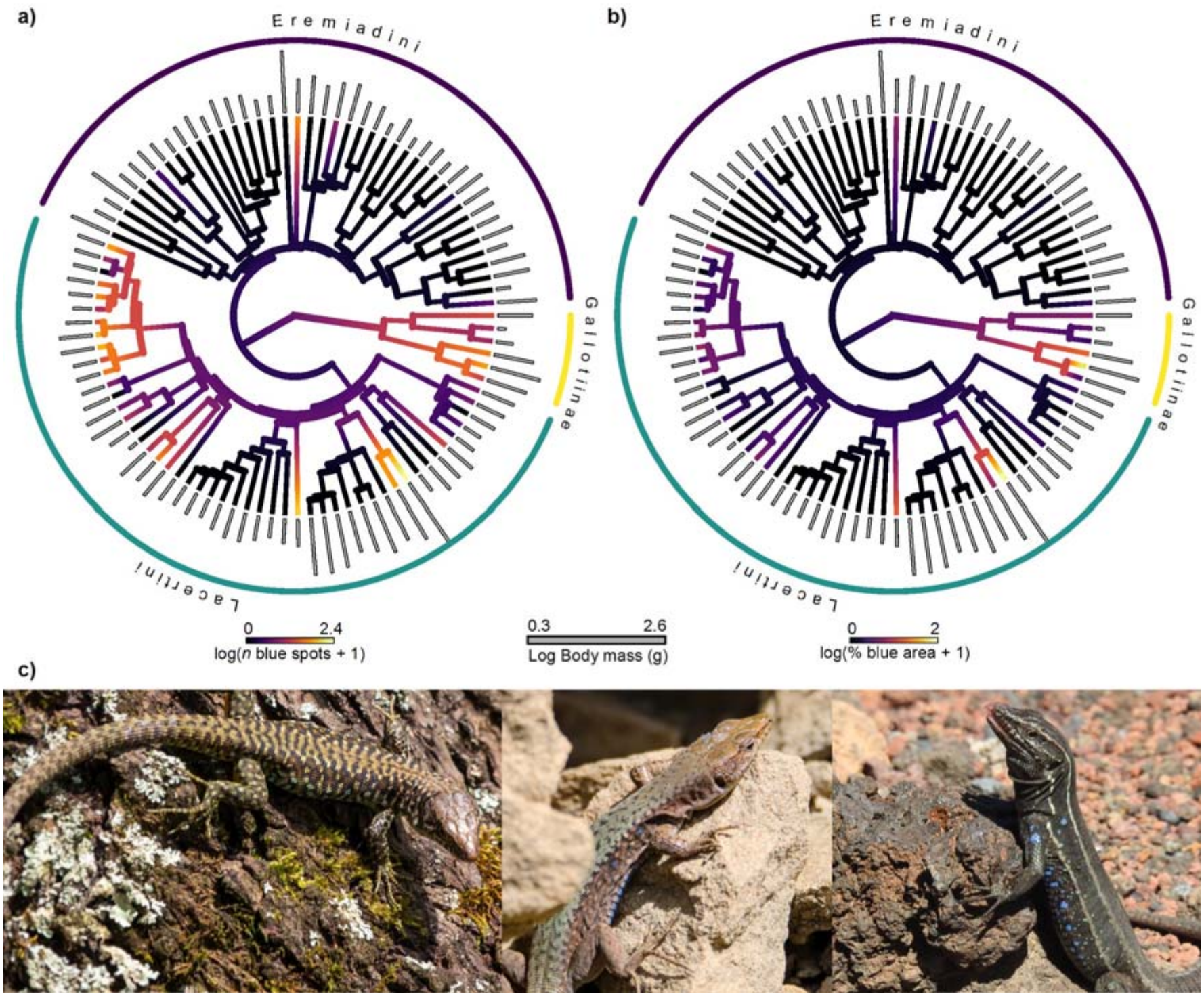
Phylogenetic relationship between the three major lineages of Lacertidae in relation to blue spots and body mass. The number of lateral blue spots (**a**) and lateral percentage area covered by blue spots (**b**) show that expression of blues are mostly clustered within Lacertini and Gallotiinae. Body mass variations are equally distributed across the tree. Ancestral state reconstructions are for visual purposes only and used to facilitate the visualization of the distribution of blue spots across the tree. From left to right, **c)** shows representatives of Eremiadini (*Adolfus jacksoni*, CC BY-NC Julian Gums), Lacertini (*Darevskia saxicola*, CC BY-NC Евгения (Evgenia)), and Gallotiinae (*Gallotia caesaris*, CC BY-NC Siegfried Troidl). Tree from Title et al. (Title et al. 2024) and visualizations made with *phytools* (Revell 2024).

To examine how eco-environmental gradients shape blue coloration in lacertid lizards, we standardized all continuous predictors to ensure comparability and improve model convergence. Elevation and absolute latitude were centered and scaled (subtracting the mean and dividing by one standard deviation). Habitat type was converted to an ordinal numeric variable reflecting increasing habitat openness (Closed = 1, Semi-open = 2, Open = 3). Log-transformed body mass was retained in its transformed form, as it was already on an appropriate scale for comparative analyses. We then quantified the phylogenetic signal (Pagel’s λ; phytools, Revell 2024) of each coloration metric (number of blue spots and percentage of area covered). For each metric, we fitted an intercept-only model in *phylolm* (Ho and Ané 2014) accounting for measurement error, and compared Brownian Motion (BM) with Ornstein–Uhlenbeck (OU), and Early Burst (EB) models of trait evolution. We compared evolutionary models using the widely established difference in AIC values, following the thresholds ΔAIC ≤ 2 (models equally supported), 2 < ΔAIC < 10 (considerable support for the model with lower AIC), ΔAIC ≥ 10 (significant support for lower AIC model). Because a reduction in phylogenetic variance can occur when predictor variables themselves are phylogenetically conserved, we similarly quantified Pagel’s λ for each predictor to assess their degree of phylogenetic structure.

We then analyzed the ecological and evolutionary predictors of blue spot expression using Markov chain Monte Carlo Generalized Linear Mixed Models (*MCMCglmm*; (Hadfield 2010)), which incorporate the phylogenetic relatedness via the “*pedigree”* argument while accounting for repeated observations within species. Prior analysis, we assessed multicollinearity among predictor variables using pairwise Pearson correlations and variance inflation factors (VIFs). As correlations among predictors were weak (all |r| ≤ 0.23; Table S2), and all VIFs were below 1.09 (Table S3), we proceeded with analyzing the models. We first fitted a global model including all species to estimate broad-scale patterns across Lacertidae. Because different clades may experience distinct ecological pressures and signaling environments, we then repeated the analyses separately for the two major lineages with sufficient sampling, i.e. Lacertini and Eremiadini. Gallotiinae were excluded from lineage-specific models due to limited statistical power (only six species in our dataset). To evaluate the robustness of our results to variation in sampling effort, we additionally performed two sensitivity analyses in which the dataset was restricted to species represented by at least 15 (*n* observations = 3076; 96 species) and 20 (*n* = 2942; 88 species) individuals. These thresholds ensured adequate within-species replication, reduced the influence of sparsely sampled taxa, and minimized the risk of inferring spurious evolutionary patterns driven by uneven sampling.

In all cases and for each blue color metric, we fitted the blue spot expression as the response variable, with habitat openness, elevation, latitude, body mass, and their interactions specified as fixed effects. Interaction terms were included because the ecological effects of environmental gradients were not expected to be strictly additive; for example, the influence of elevation or latitude on coloration may differ among habitats and according to body mass, as larger species experience different thermal regimes and may respond differently to environmental conditions (Sreelatha et al. 2025). To account for repeated measurements and intraspecific variation, species identity was included as a random effect. We also included the observation date (i.e. month) as random effect to account for possible seasonal color changes. To assess model convergence, we ran five independent chains for each model and compared their posterior distributions. Convergence diagnostics indicated agreement among chains, with the Gelman-Rubin point estimates for all parameters contained between 1.00 and 1.01, and the multivariate potential scale reduction factor (psrf) stable at 1. Trace plots further confirmed stable mixing and convergence. Because we lacked strong prior expectations regarding the direction or magnitude of ecological effects on blue coloration, and because all models converged reliably, we used the default priors. Following the package’s default behavior, we incorporated measurement error by specifying the variance structure as VG ⊗ D, where *D* is a diagonal matrix of measurement-error variances and *VG* is a scalar fixed at 1.

## Results

### Blue spot variation across species and body regions

Across the 109 lacertid species examined, the occurrence of blue spots varied strongly among body regions (Table S4). Blue spots were entirely absent from the head and with only one observation on the tail (*Archaeolacerta bedriagae*). Dorsal blue spots were similarly rare, appearing in only two species (*Acanthodactylus schmidti*, *Darevskia nairensis*). In contrast, the flank was the primary location for blue coloration with 46 species (42.2% of the examined species) exhibiting them (Figure 2). As such, all the subsequent analyses have been performed on the flank region.

### Geographic variation in blue spot expression

Across the examined taxa and geographic range, blue spot coloration was concentrated primarily within the Mediterranean Basin and parts of eastern Africa (Figure 3a-b). The two coloration metrics were strongly positively correlated (Figure 3f), indicating that species with more blue spots also tended to exhibit greater blue spot coverage. Visual comparison with biome and lineage distributions (Figure 3c-e) revealed no obvious geographic clustering that could explain the observed patterns independent of the evolutionary analyses presented below.

**Figure 3.**
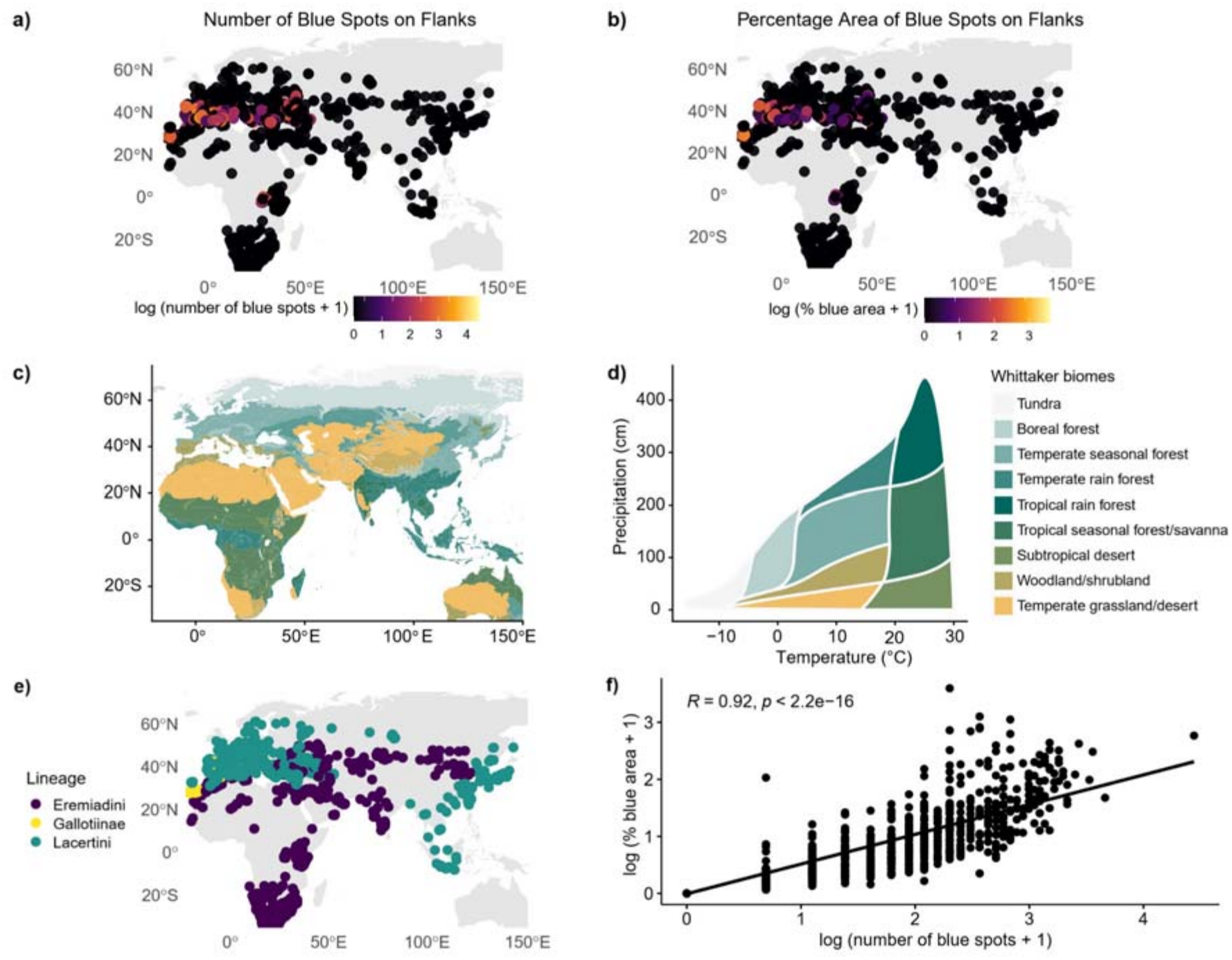
Distribution of blue spot expression over the flank region across the native range of Lacertidae in relation to habitats. Expression of blue coloration for **a)** number of spots and **b)** percentage of area covered is concentrated across the Mediterranean basin with some hotspots in central Africa. **c)** and **d)** show the Whittaker biomes across Eurasia and Africa, and **e)** shows the distribution of the three major lacertid lineages. The similar output between the two blue coloration metrics is mirrored by **f)** the strong positive correlation between these two variables. Coloration values are plotted on a logarithmic scale to improve visualization. In panels **a)**, **b)**, **e)**, and **f)** dots represent individual lizards. Maps produced with *ggplot* (Wickham 2009) and *plotbiomes* (Stefan and Levin 2023).

### Evolutionary analyses

For both blue-coloration metrics, we found strong phylogenetic signal (number of spots: λ = 0.87, *p* < 0.001; percentage area: λ = 0.73 *p* < 0.001), indicating that closely related species resemble each other in the extent of blue coloration. Evolutionary-model comparison further supported a BM model for both traits (number of spots: AIC = 162.15, weight = 0.65; percentage area: AIC = 65.86, weight = 0.64), although EB models also received substantial support (number of spots: AIC = 163.91, weight = 0.27; percentage area: AIC = 67.47, weight = 0.29), whereas support for OU models was comparatively low (number of spots: AIC = 166.50, weight = 0.07; percentage area: AIC = 70.20, weight = 0.07). We then quantified Pagel’s λ for each predictor to assess their degree of phylogenetic structure. Latitude (λ = 1.03, p < 0.001) and body mass (λ = 0.98, *p* < 0.001) exhibited strong phylogenetic signal, whereas habitat openness showed moderate phylogenetic structure (λ = 0.38, p < 0.001). In contrast, elevation exhibited weak and non-significant phylogenetic signal (λ = 0.22, p = 0.26), indicating that closely related species do not systematically occupy similar elevations.

We then evaluated whether these predictors accounted for the phylogenetic structure observed in blue spot coloration. Once elevation, body mass, habitat openness, and latitude were included in the phylogenetic mixed models, the phylogenetic variance component dropped by 32% for blue spot number (from Vphylo = 0.46 to 0.31) and by 38% for blue spot area (from Vphylo = 0.14 to 0.09) relative to the intercept-only models, and the non-phylogenetic species-level variance was close to zero in both models (Tables S5-S6).

Across both blue coloration metrics, elevation and body mass were the only predictors that were consistently associated with blue spot expression. For the number of blue spots, elevation had a clear positive effect (posterior mean (post.mean) = 0.25, 95% credible interval (CI): 0.08-0.42, pMCMC = 0.005). Similarly, body mass also showed a significant positive association (post.mean = 1.31, 95% CI: 0.17-2.57, pMCMC = 0.039); whereas latitude had a negative effect (post.mean = -0.36, 95% CI: -0.74 to -0.03, pMCMC = 0.049), and habitat openness, and all other two-way interactions had credible intervals overlapping zero (Figure 4; Table S5).

**Figure 4.**
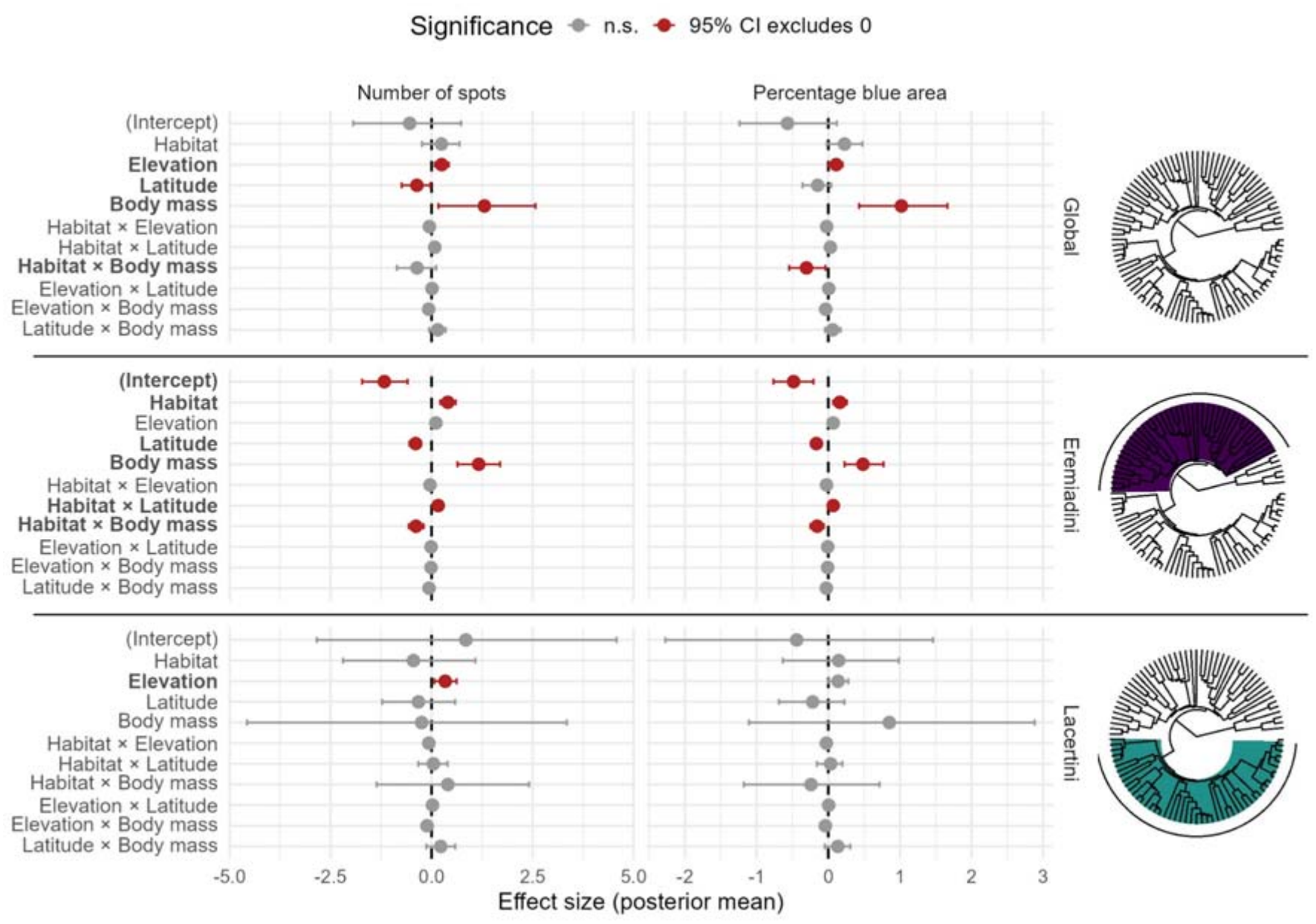
Posterior effect sizes of flank blue coloration in lacertid lizards across the global and lineage levels. Estimates are posterior means with 95% credible intervals from phylogenetic Bayesian generalized linear mixed models (MCMCglmm, Gaussian family) of the log-transformed number of blue spots (left) and percentage of flank area covered by blue spots (right), with habitat openness, elevation, absolute latitude, body mass and their two-way interactions as fixed effects, and phylogeny, species and month of observation as random effects. Significant effects (95% credible intervals (CI), not overlapping 0) are colored in red and indicated in bold in the text. Gallotiinae were not analyzed due to a low sample size in our dataset (*n* = 6). Habitat spans from closed to open habitats. Analyses made with *MCMCglmm* (Hadfield 2010) and visualized with *ggplot* (Wickham 2009) and *phytools* (Revell 2024).

For the percentage of area covered by blue, both elevation and body mass were significant positive predictors. Elevation again showed a positive effect (post.mean = 0.11, 95% CI: 0.008-0.20, pMCMC = 0.029), and body mass had a strong positive association (post.mean = 1.02, 95% CI: 0.43-1.66, pMCMC = < 0.001). A single interaction, Habitat × Body mass, was significant (post.mean = -0.30, 95% CI: -0.55 to -0.038, pMCMC = 0.022), indicating that the positive effect of body mass on blue area weakens in more open habitat types. All other predictors and interactions were non-significant (Figure 4; Table S6).

In Eremiadini (Figure 4; Tables S7-S8), blue spot number increased significantly with habitat openness (post.mean = 0.40, 95% CI: 0.21-0.60, pMCMC = < 0.001) and body mass (post.mean = 1.17, 95% CI: 0.64-1.70, pMCMC < 0.001), and decreased with latitude (post.mean = -0.40, 95% CI: -0.55 to -0.26, pMCMC < 0.001). Several interactions indicated strong ecological modulation of these effects. Habitat × Latitude was significantly positive (post.mean = 0.16, 95% CI: 0.12-0.21 pMCMC < 0.001), indicating that the negative effect of latitude becomes weaker in more open habitats; and Habitat × Body mass was strongly negative (post.mean = -0.39, 95% CI: -0.56 to -0.20, pMCMC < 0.001), showing that the positive effect of body mass is reduced in open habitats. All other interactions were non-significant. Patterns for blue area closely mirrored those for spot number. Overall, Eremiadini show strong, context-dependent ecological effects on blue coloration, consistent with their occupation of arid and environmentally heterogeneous regions.

In Lacertini (Figure 4; Tables S9-S10), elevation was the only ecological predictor associated with blue coloration. For the number of blue spots, elevation had a significant positive effect (post.mean = 0.34, 95% CI: 0.07-0.62, pMCMC = 0.020), while all other main effects and interactions showed no evidence of ecological modulation. Patterns for percentage blue area were similar, with elevation showing a positive but marginally non-significant effect (post.mean = 0.14, 95% CI: -0.003 to 0.28, pMCMC = 0.061). Thus, in contrast to Eremiadini, Lacertini exhibit only weak and largely elevation-driven variation in blue coloration.

### Sensitivity analyses

To rule out dataset-construction biases, we then assessed the robustness of our model outputs by repeating the same analyses on two different subsets. First, we included only those species for which we collected 15 or more images (i.e. 3076 individuals, 96 species), and elevation and body mass remained positive predictors of both blue coloration metrics, whereas the negative association between latitude and the number of blue spots was no longer supported (post.mean = -0.31, 95% CI: -0.69 to 0.05, pMCMC = 0.097; Table S11-S12). Similarly, we ran the same analyses for entries with at least 20 images (i.e. 2942 individuals, 88 species). Elevation and body mass again positively predicted the number of blue spots, whereas for the percentage of blue area only body mass remained significant (elevation: post.mean = 0.10, 95% CI: -0.009 to 0.20, pMCMC = 0.069). The association between latitude and the number of blue spots was again not supported (pMCMC = 0.144; Table S13-S14).

Because the highest-elevation observations were confined to Lacertini (Figure S2; Table S15), we further evaluated whether the positive elevational association was driven by a small number of extreme observations by repeating the global analyses after removing the 10 highest-elevation records, as well as the Lacertini models without these records, thereby trimming the upper tail of the distribution while retaining the full elevational gradient represented in the dataset. In the global models, the positive effect of elevation remained significant for both blue coloration metrics, indicating that the observed association is not solely driven by a small number of extreme observations (Figure S3). Within Lacertini, the effect remained significant for blue spot number (post.mean = 0.31, 95% CI: 0.05-0.59, pMCMC = 0.026), but not for percentage blue area (post.mean = 0.12, 95% CI: -0.02 to 0.27, pMCMC = 0.095; Figure S3).

## Discussion

Here, we tested whether blue spot coloration in lacertid lizards varies across environmental and organismal gradients and whether these associations differ among major lineages and body regions. As we found that blue spot coloration is concentrated on the flanks, we focused our analyses on this body region. As predicted, blue spot expression is positively associated with elevation and body mass across the family. In contrast to our expectation of broadly consistent ecological relationships across lineages, these effects are lineage dependent, with Eremiadini showing stronger context-dependent ecological effects than Lacertini. Although blue spot coloration exhibits detectable phylogenetic structure across the lacertid family, environmental and organismal predictors included in the models accounted for a measurable component of this structure, reducing phylogenetic variance by 32-to-38% across blue spot metrics. However, because latitude and body mass, and to a lesser extent habitat openness, are themselves phylogenetically structured, this reduction does not necessarily indicate that these predictors explain coloration independently of evolutionary history, and may partly reflect variation shared through common ancestry. This pattern is consistent with previous work in lizards showing color traits often exhibit evolutionary lability and strong environmental sensitivity despite shared ancestry (Stuart-Fox and Ord 2004).

A central finding is the generally positive association between blue spot coloration and elevation. Although statistical support varied among lineages, the direction of the effect was consistent across all analyses. High elevation environments impose a suite of thermal and optical constraints such as cooler temperatures, higher UV exposure, and clearer atmospheric conditions, all of which may influence both the production and perception of blue coloration. Work on lacertids has emphasized that blue flank coloration is produced by structural and pigmentary mechanisms and often includes a pronounced UV reflectance (Brejcha et al. 2026), producing signals that are highly conspicuous to conspecifics but less so to many predators (Pérez i de Lanuza and Font 2010). Importantly, blue patches themselves do not function as thermoregulatory structures. However, studies in *Sceloporus* suggest that blue coloration may be a temperature-sensitive social signal whose chromatic properties and visibility depend on body temperature and ambient light (Stephenson et al. 2017, Robinson and Gifford 2018). It is thus plausible that increased blue patch expression at higher elevations may reflect environments where cooler temperatures reduce the costs of conspicuous signaling and high irradiance enhances signal efficacy. However, because elevation covaries with multiple environmental factors, these potential mechanisms cannot be distinguished from other elevation-related conditions with our data. Although this positive association between elevation and expression of blue coloration is driven primarily by few high-elevation observations (Figure S2), the effect is consistent in direction across lineages, remains largely robust in the sensitivity analyses, except for the percentage of blue area in species with at least 20 observations, and aligns with mechanistic expectations about signaling environments at high altitude (Reguera et al. 2014, Moreno-Rueda et al. 2021).

Body mass also emerged as a robust predictor of blue coloration. Larger species may experience different thermal regimes due to lower surface-area-to-volume ratios, reflecting broad macroecological patterns in lizard body size across environmental gradients (Meiri 2008), potentially reducing the thermoregulatory costs of displaying conspicuous coloration. Alternatively, larger individuals may simply have more flank area available for ornamentation or may invest more heavily in visual signals associated with resource-holding potential (Badiane and Font 2021) and intraspecific competition (Huyghe et al. 2005). Experimental and comparative work in lacertids indicates that blue flank coloration functions prominently in male-male signaling, often mediating contest outcomes and social dominance (Pérez i de Lanuza and Font 2010), which is consistent with greater investment in such signals in larger-bodied taxa. Although we could not determine sex of individuals from image data, the consistent positive effect of body mass across datasets supports the idea that morphological and physiological constraints interact with environmental gradients to shape the expression of structural coloration. Recent macroevolutionary analyses show that body size (snout-vent length) in lacertids evolves under markedly different ecological and historical contexts across radiations, with Eremiadini and Lacertini responding to distinct climatic and structural habitat pressures (Vicent-Castelló et al. 2025). These observations suggest that body mass is itself an eco-evolutionary trait shaped by lineage-specific thermal and habitat regimes, which may in turn influence the expression of blue coloration. Moreover, latitude was negatively associated with the number of blue spots, although this association lost support when the analyses were restricted to species with at least 15 or 20 observations (Tables S11-S14). This pattern echoes the classic observation, dating back to naturalists such as von Humboldt, that animal coloration becomes more diverse and conspicuous towards the tropics, although the generality of this pattern remains debated (Dalrymple et al. 2015). In lacertids, the higher number of blue spots at lower latitudes may reflect higher irradiance enhancing signal efficacy, warmer conditions reducing the thermal costs of conspicuous coloration, or the geographic distribution of particular lineages. Although latitudinal gradients in temperature and UV radiation are well documented, they may be too coarse to capture the fine-scale ecological variation that directly shapes visual environments.

Furthermore, the strong phylogenetic signal detected for latitude suggests that this association may partly reflect the geographic distributions of major lacertid lineages rather than, or in addition to, an independent effect of latitude itself. Indeed, lacertid blue coloration often operates within highly local visual contexts determined by vegetation structure, substrate, and incident light spectra (Ábalos 2021). Although habitat openness did not show a significant main effect in the global models, its interaction with body mass in the global model and its stronger effects within Eremiadini suggest that vegetation structure may influence blue spot coloration in a lineage- and context-dependent manner. By contrast, elevation showed more consistent associations across both coloration metrics. This finding echoes broader ecology theory and empirical work showing that color evolution is often associated with local environmental conditions rather than broad geographic proxies (Endler 1993, Allen et al. 2020, Goldenberg et al. 2022, Sreelatha et al. 2025).

Beyond variation in extent, our dataset also revealed that blue coloration was overwhelmingly concentrated on the flanks, with 42% of examined species exhibiting blue flank patches. This anatomical bias aligns with long-standing theory on the trade-off between natural and sexual selection in lizards where dorsal surfaces tend to be cryptic due to exposure to visually guided predators, whereas lateral and ventrolateral regions often host conspicuous, socially relevant signals that can be selectively revealed during displays (Whiting et al. 2006). Blue and UV-blue patches in lacertids are frequently located on the flanks or gular region (Molina-Borja et al. 2006, Font et al. 2009), where they function as relatively private signals directed at conspecifics while minimizing detection by predators. The predominance of blue spots on the flanks is therefore consistent with previous observations from lacertids, although our study does not directly test signaling function. Moreover, different forms of blue coloration may differ substantially in their spectral properties and underlying mechanisms, and should not necessarily be considered equivalent phenotypes. Although some lizard taxa exhibit extensive blue coloration across the dorsum or body, often linked to relaxed predation or non-adaptive by-products of melanocortin pathways (Raia et al. 2010) or even cryptic functions in specific visual backgrounds (Macedonia et al. 2009), such cases appear to be exceptions rather than the rule within Lacertidae.

A key implication of our results is that the strength and consistency of trait-environment relationships varied among major lineages, indicating that environmental sensitivity itself differs across clades. Eremiadini exhibited strong and repeatable trait-environment coupling, with blue coloration increasing with habitat openness and body mass, and decreasing with latitudinal distribution. Lacertini, by contrast, exhibited only a positive effect of elevation on blue spot number, with a similar but marginally non-significant trend for blue area, with no other ecological associations. Although this contrast could partly reflect differences in the geographic distributions and environmental heterogeneity occupied by the two clades (Figure 3), it nevertheless suggests that environmental correlates of blue spot coloration are expressed differently across major lacertid lineages. One possible explanation is that the evolutionary history and functional deployment of blue coloration differ among lineages. For example, some lacertids rely more heavily on blue-UV signals for social communication, while others emphasize behavioral displays or alternative chromatic cues (Pérez i de Lanuza and Font 2010). Moreover, Eremiadini occupy extreme, steep environmental gradients such as deserts- and semi-deserts and open areas (Arnold et al. 2007), where open-and-semi open habitats and latitude may modulate operative temperatures, UV exposure, and signal visibility, though these mechanisms were not directly tested here. Consistent with this context dependence, the positive Habitat × Latitude interaction indicates that the decline in blue spot expression with latitude is attenuated in more open habitats, whereas the negative Habitat × Body mass interaction suggests that the positive association with body mass is weaker where open habitats may already favor signal visibility. In contrast, Lacertini occupy milder, more buffered habitats such as temperate European and Mediterranean climates, forest-edge or mosaic habitats (Arnold et al. 2007), and with less extreme thermal variation. Moreover, Lacertini include the highest-elevation records of our dataset (Table S15), so that elevation may represent the main environmental axis along which blue coloration varies in this lineage, although this association was weaker for blue area and partly sensitive to the highest-elevation records (Figure S3). Such differences could constrain or redirect how environmental gradients shape signal evolution. More broadly, these results reinforce the view that macroecological patterns in blue coloration cannot be assumed to be uniform across clades. An important next step will be to test whether blue coloration is ancestral in some lacertid lineages and whether it is evolutionarily labile or conserved across the tree. Expanding taxonomic breadth with broader and more balanced sampling would place our ecological results in a deeper evolutionary context: repeated gains would suggest convergent evolution under similar environmental or social pressures, whereas repeated losses would imply that maintaining blue coloration depends on ecological conditions, signal costs, or lineage-specific constraints.

Several limitations warrant consideration. First, sex-specific patterns could not be assessed because photographs rarely provide reliable cues for sex determination, and metadata seldom include such information. If blue coloration is sexually dichromatic in some species (Pérez i de Lanuza et al. 2013), pooling sexes may obscure within-species variation, although our analyses were designed to investigate patterns among species rather than between sexes. Second, although iNaturalist provides unparalleled geographic coverage, image quality and observer bias may introduce noise into trait measurements. Nonetheless, our large sample size, conservative filtering procedures, repeatability analyses, and consistent results across sensitivity analyses effectively mitigate these concerns. Moreover, because our analyses rely on photographs, we quantify blue coloration as it appears in the human visual spectrum and therefore do not capture potential variation in UV reflectance or polychromatism. Many lacertids exhibit UV-biased structural blues (Pérez i de Lanuza and Font 2010, Brejcha et al. 2026), and UV components can play important roles in social signaling (Badiane and Font 2021). Although this limitation is unlikely to affect our macroecological analyses, it should be considered when interpreting evolutionary patterns, as spectrally distinct blue phenotypes (Brejcha et al. 2026) may be grouped within the same operational category.

Overall, our study highlights the joint roles of environmental gradients, organismal traits, and evolutionary history in shaping blue spot coloration across Lacertidae, and suggests that phylogenetic signal does not necessarily reflect inherited evolutionary constraints alone (Freckleton and Jetz 2009, Ackerly 2009, Relyea et al. 2021, Cai et al. 2024). By integrating large-scale image-based datasets with phylogenetic comparative methods, we show that blue spot expression increases with body mass and elevation and decreases with latitude, and that ecological sensitivity itself can be a lineage-specific property. Future work combining behavioral experiments, physiological measurements, and genomic analyses will be essential to disentangle the mechanisms linking environment, morphology, and the evolution of structural coloration.

## Data and code availability statement

All data and code are provided in our supplementary materials and repository: https://doi.org/10.5281/zenodo.21173264

## Ethics approval statement

No ethical approval was required for this project.

## Acknowledgements

We thank Raoul Van Damme for productive discussions and suggestions to improve the work.

