## Supplementary Information for "Environmental gradients and phylogenetic history shape variation in blue spot flank coloration in lacertid lizards"

### Ecography

#### Table of Contents:



| | |
| --- | --- |
| Supplementary Methods: operation of the BlueSpot_Macro_v.01 macro in ImageJ (Figure S1) | Page 2 |
| Figure S2. Relationship between elevation and flank blue spot coloration | Page 4 |
| Figure S3. Posterior effect sizes after excluding the 10 highest-elevation records | Page 5 |
| Table S1. Definitions of the examined body regions | Page 6 |
| Table S2. Pairwise correlations among predictors | Page 7 |
| Table S3. Multicollinearity diagnostics | Page 8 |
| Table S4. Blue spot coloration across body regions and species | Page 9 |
| Table S5. Global model: number of blue spots | Page 10 |
| Table S6. Global model: percentage area of blue spots | Page 11 |
| Table S7. Eremiadini: number of blue spots | Page 12 |
| Table S8. Eremiadini: percentage area of blue spots | Page 13 |
| Table S9. Lacertini: number of blue spots | Page 14 |
| Table S10. Lacertini: percentage area of blue spots | Page 15 |
| Table S11. Species with at least 15 observations: number of blue spots | Page 16 |
| Table S12. Species with at least 15 observations: percentage area of blue spots | Page 17 |
| Table S13. Species with at least 20 observations: number of blue spots | Page 18 |
| Table S14. Species with at least 20 observations: percentage area of blue spots | Page 19 |
| Table S15. The 10 highest individual elevation records | Page 20 |
| Supplementary References | Page 21 |

#### ***Supplementary Methods***

Image analysis was performed in ImageJ using a custom macro, *BlueSpot_Macro_v.01*, to standardize the measurement workflow (Fig. S1). For each image, the macro sequentially guided the user through four predefined body regions: the dorsum, flank, head, and tail. For each region present in the image, the region of interest (ROI) was manually delineated using the polygon selection tool, after which its area was measured using the ImageJ *Measure* function. Within each ROI, individual blue spots were subsequently delineated manually using the polygon selection tool and their areas were measured separately. The macro recorded the total number of blue spots and the area of each individual spot within each body region. Based on these measurements, it calculated the total blue-spot area, the percentage of the body-region area covered by blue spots [(total blue-spot area / body-region area) × 100], and the mean and standard deviation of individual blue-spot area. The resulting measurements were automatically compiled into a results table for each body region and image. The complete macro is provided in the Supplementary Information to facilitate reproducibility.

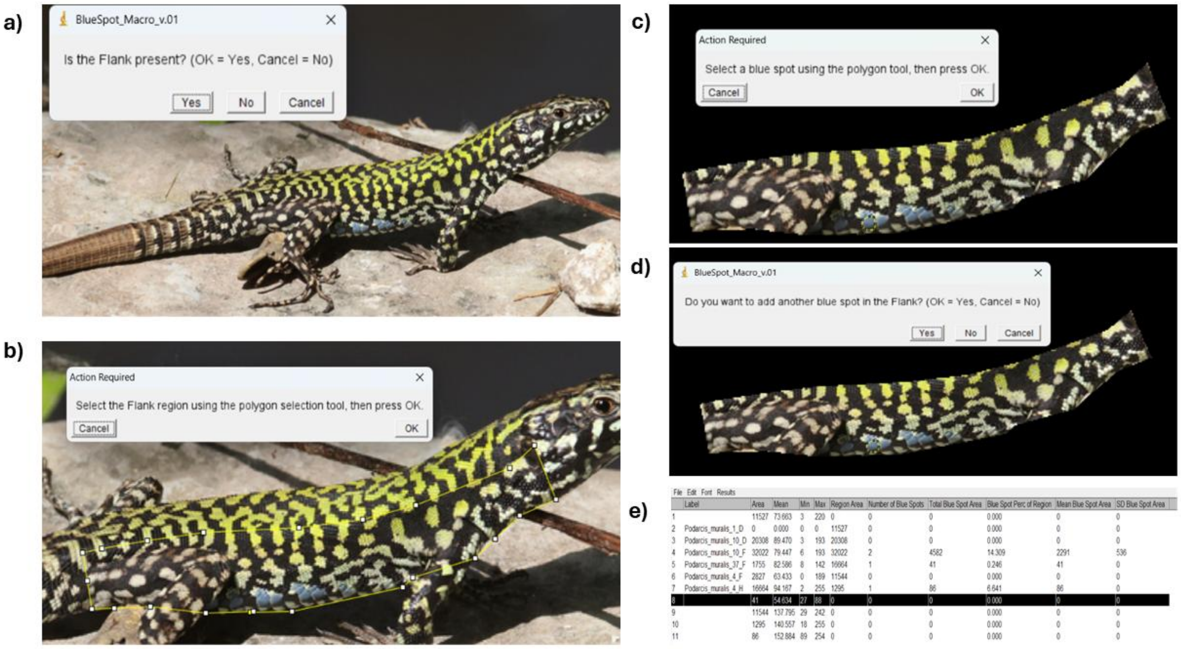



| | Label | Area | Mean | Min | Max | Region Area | Number of Blue Spots | Total Blue Spot Area | Blue Spot Perc of Region | Mean Blue Spot Area | SD Blue Spot Area |
|---|---|---|---|---|---|---|---|---|---|---|---|
| 1 | | 11527 | 73.663 | 3 | 220 | 0 | 0 | 0 | 0.000 | 0 | 0 |
| 2 | Podarcis_muralis_1_D | 0 | 0.000 | 0 | 0 | 11527 | 0 | 0 | 0.000 | 0 | 0 |
| 3 | Podarcis_muralis_10_D | 20308 | 89.470 | 3 | 193 | 20308 | 0 | 0 | 0.000 | 0 | 0 |
| 4 | Podarcis_muralis_10_F | 32022 | 79.447 | 6 | 193 | 32022 | 2 | 4582 | 14.309 | 2291 | 536 |
| 5 | Podarcis_muralis_37_F | 1755 | 82.586 | 8 | 142 | 16664 | 1 | 41 | 0.246 | 41 | 0 |
| 6 | Podarcis_muralis_4_F | 2827 | 63.433 | 0 | 189 | 11544 | 0 | 0 | 0.000 | 0 | 0 |
| 7 | Podarcis_muralis_4_H | 16664 | 94.167 | 2 | 255 | 1295 | 1 | 86 | 6.641 | 86 | 0 |
| 8 | | 41 | 54.634 | 27 | 88 | 0 | 0 | 0 | 0.000 | 0 | 0 |
| 9 | | 11544 | 137.795 | 29 | 242 | 0 | 0 | 0 | 0.000 | 0 | 0 |
| 10 | | 1295 | 140.557 | 18 | 255 | 0 | 0 | 0 | 0.000 | 0 | 0 |
| 11 | | 86 | 152.884 | 89 | 254 | 0 | 0 | 0 | 0.000 | 0 | 0 |

**Figure S1.** Workflow of the ImageJ macro *BlueSpot_Macro_v.01* used to delineate body regions and quantify blue spots, illustrated for the flank of a common wall lizard (*Podarcis muralis*; photograph CC BY-NC Heiner Ziegler, iNaturalist). **a)** The macro asks whether the body region (region of interest, ROI) is visible in the photograph; **b)** if so, the ROI (here the flank, outlined in yellow) is delineated with the polygon selection tool following the definitions in Table S1; **c)** each blue spot within the ROI is outlined with the polygon selection tool; **d)** step **c** is repeated for every additional spot; **e)** the macro returns a results table with the number of blue spots and the percentage of the ROI covered by blue spots. The procedure is repeated for the head, dorsum and tail of each photograph and is run once per species, returning one output file per species.

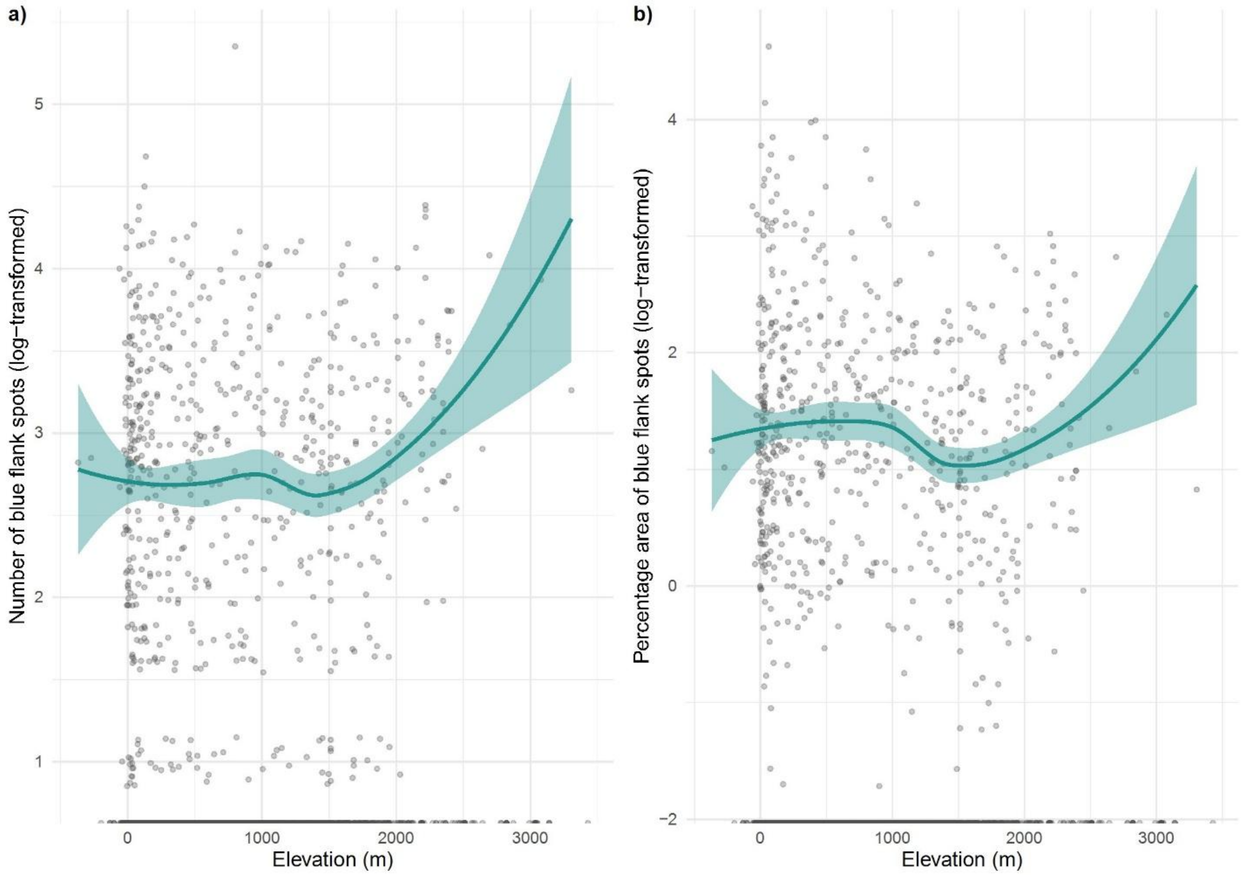


**Figure S2. Altitude variation in relation to flank blue color expression.** Panel **a**) focuses on number of blue spots, whereas panel **b)** focuses on the percentage area of blue color. Points represent individuals, trend line is the locally weighted regression (LOESS), and shaded area is the 95% confidence interval around that LOESS.

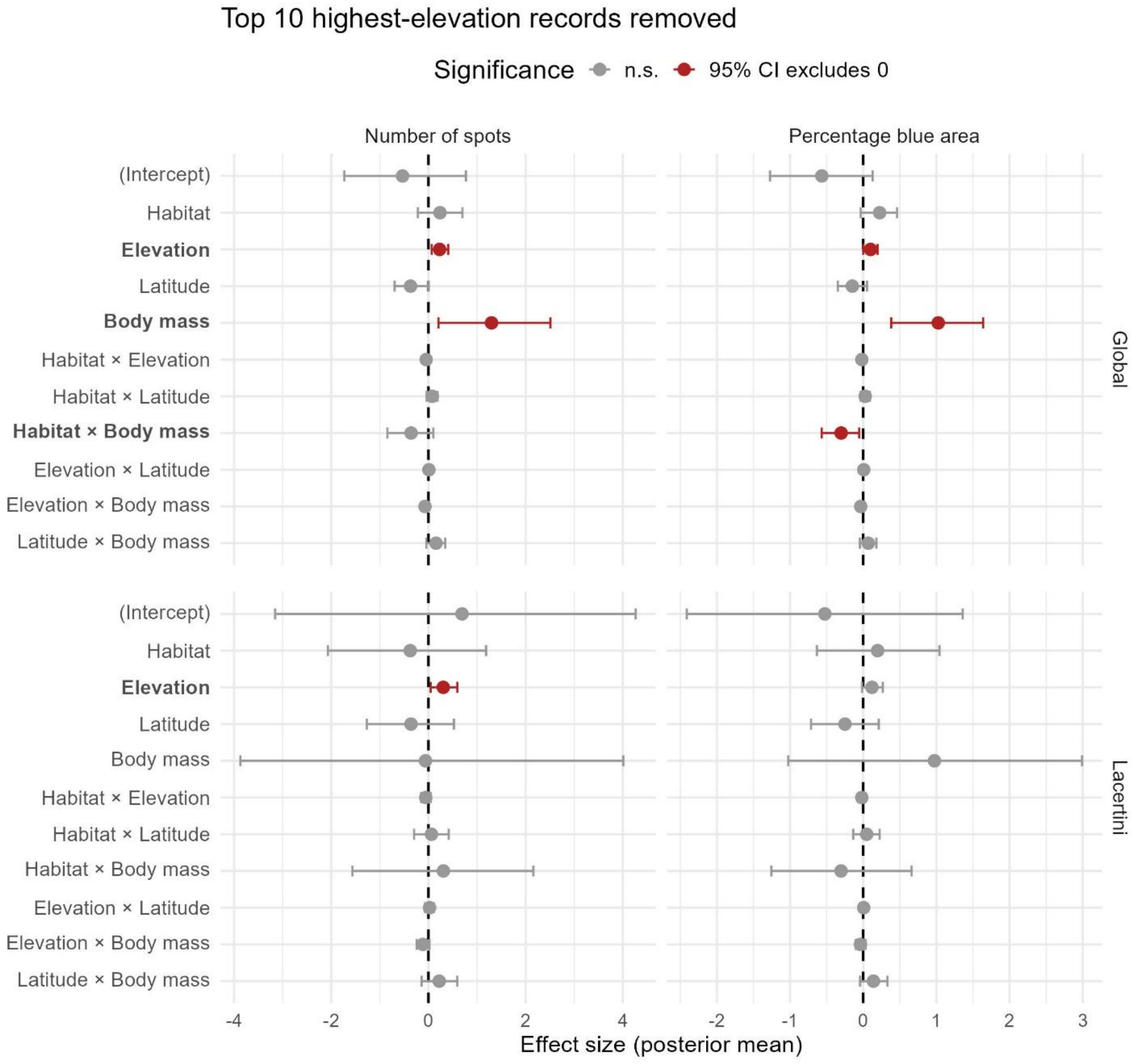


**Figure S3. Posterior effect sizes of flank blue coloration in lacertid lizards excluding high elevation observations (i.e. the 10 highest-elevation records; Table S15) at the global level (top) and within Lacertini (bottom).** Significant effects (95% credible intervals (CI), not overlapping 0) are colored in red and indicated in bold in the text. For a list of excluded individuals/taxa see Table S15.

**Table S1.** Definitions used in this study to delineate the examined body regions. See Figure 1 in the main text for their visual illustration.

| Body Part | Definition | Source |
| --- | --- | --- |
| Head | Measured from the tip of the snout to the posterior border of the collar, and between the left and right eye insertions, as viewed dorsally. | Žagar et al. (2012) |
| Dorsum | The region of scales on the dorsal surface, extending laterally to the point where the orientation of the scales changes, forming a distinct bend that is typically accompanied by a ridge. | Speybroeck et al. (2016) |
| Tail | From a dorsal perspective, the region extending caudally from the posterior margin of the hind limbs to the tip of the tail. | Speybroeck et al. (2016) |
| Flank | The region of scales between the dorsal and ventral bends of the body, typically bordered by two distinct ridges. | Speybroeck et al. (2016) |

**Table S2. Pairwise correlations among predictors.** Pearson (r) correlations among all environmental variables and organismal trait are here reported.

| Predictor | Elevation | Latitude | Habitat openness | Log body mass |
| --- | --- | --- | --- | --- |
| Elevation | 1.00 | -0.09 | 0.02 | -0.08 |
| Latitude | -0.09 | 1.00 | -0.23 | 0.21 |
| Habitat openness | 0.02 | -0.23 | 1.00 | -0.20 |
| Log body mass | -0.08 | 0.21 | -0.20 | 1.00 |

**Table S3. Multicollinearity diagnostics.** Variance inflation factors (VIF) calculated for all predictor variables included in the models.

| **Predictor** | **VIF** |
| --- | --- |
| Elevation | 1.01 |
| Latitude | 1.09 |
| Habitat openness | 1.08 |
| Log body mass | 1.07 |

**Table S4. Blue coloration distribution across the examined lacertid lizards.** The expression of blue spots are primarily confined in the flank region.

| Body Region | Total Species | Species With Blue Spots | Percentage (%) With Blue Spots |
| --- | --- | --- | --- |
| Dorsum | 109 | 2 | 1.83 |
| Flank | 109 | 46 | 42.2 |
| Head | 109 | 0 | 0 |
| Tail | 109 | 1 | 0.917 |

**Table S5. Summary model of number of blue spots on the flank region at global level**. **Post.mean**: posterior mean; **l-95% CI**: lower 95% credible intervals; **u-95% CI**: upper 95% credible intervals; **eff.samp**: effective sample size.

**Random effects: ~animal**

| | post.mean | l-95% CI | u-95% CI | eff.samp |
|---|---|---|---|---|
| animal | 0.3132 | 0.1727 | 0.4872 | 74.8 |

**Random effects: ~Species**

| | post.mean | l-95% CI | u-95% CI | eff.samp |
|---|---|---|---|---|
| Species | 0.02038 | 1.981e-16 | 0.05439 | 48.2 |

**Random effects: ~Month**

| | post.mean | l-95% CI | u-95% CI | eff.samp |
|---|---|---|---|---|
| Month | 5.663e-05 | 6.069e-17 | 0.0003044 | 417.7 |

**Residual: ~units**

| | post.mean | l-95% CI | u-95% CI | eff.samp |
|---|---|---|---|---|
| units | 0.3683 | 0.3491 | 0.3862 | 3000 |

| | post.mean | l-95% CI | u-95% CI | eff.samp | pMCMC | |
|---|---|---|---|---|---|---|
| (Intercept) | -0.541596 | -1.93933 | 0.730231 | 3000 | 0.414 | |
| Vegetation | 0.24285 | -0.237667 | 0.691046 | 2793 | 0.307 | |
| Elevation | 0.249412 | 0.08054 | 0.424379 | 3393 | 0.005 | ** |
| Latitude | -0.363518 | -0.742484 | -0.031416 | 3000 | 0.049 | * |
| Log.Body.mass | 1.30674 | 0.167971 | 2.57066 | 2614 | 0.039 | * |
| Vegetation : Elevation | -0.055021 | -0.11256 | 0.005193 | 3354 | 0.067 | . |
| Vegetation : Latitude | 0.077999 | -0.037983 | 0.188941 | 2593 | 0.178 | |
| Elevation : Latitude | 0.009178 | -0.025832 | 0.045793 | 3000 | 0.617 | |
| Latitude : Log.Body.mass | 0.151857 | -0.059494 | 0.347877 | 1040 | 0.141 | |
| Elevation : Log.Body.mass | -0.072194 | -0.147404 | 0.005091 | 3000 | 0.069 | . |
| Vegetation : Log.Body.mass | -0.36065 | -0.860018 | 0.112632 | 2792 | 0.141 | |

**Signif. codes**: 0 ‘***’ 0.001 ‘**’ 0.01 ‘*’ 0.05 ‘.’ 0.1 ‘ ’ 1

**Table S6. Summary model of percentage area of blue spots on the flank region at global level**. **Post.mean**: posterior mean; **l-95% CI**: lower 95% credible intervals; **u-95% CI**: upper 95% credible intervals; **eff.samp**: effective sample size.

**Random effects: ~animal**

| | post.mean | l-95% CI | u-95% CI | eff.samp |
|---|---|---|---|---|
| animal | 0.08644 | 0.0429 | 0.1327 | 193 |

**Random effects: ~Species**

| | post.mean | l-95% CI | u-95% CI | eff.samp |
|---|---|---|---|---|
| Species | 0.006809 | 2.541e-14 | 0.01741 | 103.6 |

**Random effects: ~Month**

| | post.mean | l-95% CI | u-95% CI | eff.samp |
|---|---|---|---|---|
| Month | 2.161e-05 | 6.735e-17 | 0.0001041 | 481.2 |

**Residual: ~units**

| | post.mean | l-95% CI | u-95% CI | eff.samp |
|---|---|---|---|---|
| units | 0.1238 | 0.1179 | 0.1304 | 3000 |

| | post.mean | l-95% CI | u-95% CI | eff.samp | pMCMC | |
|---|---|---|---|---|---|---|
| (Intercept) | -0.568772 | -1.23839 | 0.11963 | 3000 | 0.097 | . |
| Vegetation | 0.227466 | -0.020457 | 0.47668 | 3000 | 0.077 | . |
| Elevation | 0.110153 | 0.00791 | 0.201381 | 3000 | 0.029 | * |
| Latitude | -0.148086 | -0.357601 | 0.041928 | 3000 | 0.153 | |
| Log.Body.mass | 1.02126 | 0.430778 | 1.66362 | 3000 | 0.001 | *** |
| Vegetation : Elevation | -0.022721 | -0.05959 | 0.008911 | 3017 | 0.174 | |
| Vegetation : Latitude | 0.029756 | -0.032317 | 0.097098 | 2297 | 0.364 | |
| Elevation : Latitude | 0.006654 | -0.014639 | 0.027632 | 3000 | 0.539 | |
| Latitude : Log.Body.mass | 0.062006 | -0.045397 | 0.172264 | 2146 | 0.281 | |
| Elevation : Log.Body.mass | -0.036554 | -0.082834 | 0.003144 | 2846 | 0.088 | . |
| Vegetation : Log.Body.mass | -0.303151 | -0.545668 | -0.037774 | 3000 | 0.022 | * |

**Signif. codes**: 0 ‘***’ 0.001 ‘**’ 0.01 ‘*’ 0.05 ‘.’ 0.1 ‘ ’ 1

**Table S7. Summary model of number of blue spots in Eremiadini**. **Post.mean**: posterior mean; **l-95% CI**: lower 95% credible intervals; **u-95% CI**: upper 95% credible intervals; **eff.samp**: effective sample size.

**Random effects: ~animal**

| | post.mean | l-95% CI | u-95% CI | eff.samp |
| --- | --- | --- | --- | --- |
| animal | 0.003599 | 1.708e-16 | 0.01141 | 9.5 |

**Random effects: ~Species**

| | post.mean | l-95% CI | u-95% CI | eff.samp |
| --- | --- | --- | --- | --- |
| Species | 0.001762 | 1.238e-16 | 0.00575 | 7.7 |

**Random effects: ~Month**

| | post.mean | l-95% CI | u-95% CI | eff.samp |
| --- | --- | --- | --- | --- |
| Month | 1.832e-05 | 7.296e-17 | 8.394e-05 | 248.4 |

**Residual: ~units**

| | post.mean | l-95% CI | u-95% CI | eff.samp |
| --- | --- | --- | --- | --- |
| units | 0.07524 | 0.0699 | 0.08126 | 3000 |

| | **post.mean** | **l-95% CI** | **u-95% CI** | **eff.samp** | **pMCMC** | |
| --- | --- | --- | --- | --- | --- | --- |
| (Intercept) | -1.16942 | -1.72088 | -0.593732 | 2445 | <3e-04 | *** |
| Vegetation | 0.402134 | 0.21402 | 0.597516 | 870 | <3e-04 | *** |
| Elevation | 0.105495 | -0.022869 | 0.238695 | 3000 | 0.109 | |
| Latitude | -0.394937 | -0.547959 | -0.258718 | 2746 | <3e-04 | *** |
| Log.Body.mass | 1.16747 | 0.640506 | 1.69506 | 3000 | <3e-04 | *** |
| Vegetation : Elevation | -0.038589 | -0.085462 | 0.004311 | 2508 | 0.098 | . |
| Vegetation : Latitude | 0.163262 | 0.120995 | 0.20764 | 2711 | <3e-04 | *** |
| Elevation : Latitude | -0.012523 | -0.035917 | 0.009872 | 3000 | 0.294 | |
| Latitude : Log.Body.mass | -0.063176 | -0.143209 | 0.023233 | 2652 | 0.135 | |
| Elevation : Log.Body.mass | -0.014518 | -0.071185 | 0.041204 | 3000 | 0.601 | |
| Vegetation : Log.Body.mass | -0.387325 | -0.564408 | -0.198543 | 2213 | <3e-04 | *** |

**Signif. codes**: 0 ‘***’ 0.001 ‘**’ 0.01 ‘*’ 0.05 ‘.’ 0.1 ‘ ’ 1

**Table S8. Summary model of percentage area of blue spots in Eremiadini**. **Post.mean**: posterior mean; **l-95% CI**: lower 95% credible intervals; **u-95% CI**: upper 95% credible intervals; **eff.samp**: effective sample size.

**Random effects: ~animal**

| | post.mean | l-95% CI | u-95% CI | eff.samp |
| --- | --- | --- | --- | --- |
| animal | 1.561e-09 | 1.509e-16 | 9.772e-11 | 178.8 |

**Random effects: ~Species**

| | post.mean | l-95% CI | u-95% CI | eff.samp |
| --- | --- | --- | --- | --- |
| Species | 0.0006216 | 1.699e-10 | 0.001398 | 864.7 |

**Random effects: ~Month**

| | post.mean | l-95% CI | u-95% CI | eff.samp |
| --- | --- | --- | --- | --- |
| Month | 5.735e-06 | 6.565e-17 | 1.826e-05 | 1562 |

**Residual: ~units**

| | post.mean | l-95% CI | u-95% CI | eff.samp |
| --- | --- | --- | --- | --- |
| units | 0.02599 | 0.02402 | 0.02805 | 3000 |

| | post.mean | l-95% CI | u-95% CI | eff.samp | pMCMC | |
| --- | --- | --- | --- | --- | --- | --- |
| (Intercept) | -0.4838 | -0.765221 | -0.206923 | 3000 | 0.001 | *** |
| Vegetation | 0.162215 | 0.069524 | 0.259677 | 3000 | 0.001 | ** |
| Elevation | 0.068978 | -0.006257 | 0.141319 | 2459 | 0.073 | . |
| Latitude | -0.166243 | -0.237822 | -0.088617 | 3000 | <3e-04 | *** |
| Log.Body.mass | 0.48389 | 0.227695 | 0.771183 | 3000 | 0.001 | ** |
| Vegetation : Elevation | -0.02463 | -0.049448 | 0.001145 | 2446 | 0.058 | . |
| Vegetation : Latitude | 0.069327 | 0.0457 | 0.092702 | 2591 | <3e-04 | *** |
| Elevation : Latitude | -0.007315 | -0.02009 | 0.006286 | 3000 | 0.279 | |
| Latitude : Log.Body.mass | -0.027466 | -0.067494 | 0.015205 | 3000 | 0.185 | |
| Elevation : Log.Body.mass | -0.008586 | -0.039917 | 0.022256 | 3000 | 0.602 | |
| Vegetation : Log.Body.mass | -0.155187 | -0.249081 | -0.062605 | 3000 | 0.002 | ** |

**Signif. codes**: 0 ‘***’ 0.001 ‘**’ 0.01 ‘*’ 0.05 ‘.’ 0.1 ‘ ’ 1

**Table S9. Summary model of number of blue spots in Lacertini**. **Post.mean**: posterior mean; **l-95% CI**: lower 95% credible intervals; **u-95% CI**: upper 95% credible intervals; **eff.samp**: effective sample size.

**Random effects: ~animal**

| | post.mean | l-95% CI | u-95% CI | eff.samp |
|---|---|---|---|---|
| animal | 0.824 | 0.4214 | 1.253 | 1441 |

**Random effects: ~Species**

| | post.mean | l-95% CI | u-95% CI | eff.samp |
|---|---|---|---|---|
| Species | 0.002619 | 1.372e-16 | 0.01369 | 110.5 |

**Random effects: ~Month**

| | post.mean | l-95% CI | u-95% CI | eff.samp |
|---|---|---|---|---|
| Month | 0.0003894 | 6.295e-17 | 0.002541 | 209.1 |

**Residual: ~units**

| | post.mean | l-95% CI | u-95% CI | eff.samp |
|---|---|---|---|---|
| units | 0.5332 | 0.4947 | 0.5717 | 3176 |

| | **post.mean** | **l-95% CI** | **u-95% CI** | **eff.samp** | **pMCMC** | |
|---|---|---|---|---|---|---|
| (Intercept) | 0.84773 | -2.84075 | 4.57915 | 3000 | 0.659 | |
| Vegetation | -0.45049 | -2.19255 | 1.08545 | 3000 | 0.595 | |
| Elevation | 0.33669 | 0.06808 | 0.61914 | 2973 | 0.02 | * |
| Latitude | -0.32572 | -1.22199 | 0.584 | 3000 | 0.493 | |
| Log.Body.mass | -0.24545 | -4.56697 | 3.34735 | 3000 | 0.903 | |
| Vegetation : Elevation | -0.06863 | -0.16528 | 0.03185 | 3000 | 0.185 | |
| Vegetation : Latitude | 0.04389 | -0.32845 | 0.39525 | 3000 | 0.819 | |
| Elevation : Latitude | 0.02154 | -0.06638 | 0.1099 | 3000 | 0.637 | |
| Latitude : Log.Body.mass | 0.22594 | -0.13132 | 0.58554 | 3000 | 0.218 | |
| Elevation : Log.Body.mass | -0.11389 | -0.24649 | 0.02072 | 3000 | 0.089 | . |
| Vegetation : Log.Body.mass | 0.40101 | -1.36169 | 2.41319 | 3000 | 0.685 | |

**Signif. codes**: 0 ‘***’ 0.001 ‘**’ 0.01 ‘*’ 0.05 ‘.’ 0.1 ‘ ’ 1

**Table S10. Summary model of percentage area of blue spots in Lacertini**. **Post.mean**: posterior mean; **l-95% CI**: lower 95% credible intervals; **u-95% CI**: upper 95% credible intervals; **eff.samp**: effective sample size.

**Random effects: ~animal**

| | post.mean | l-95% CI | u-95% CI | eff.samp |
|---|---|---|---|---|
| animal | 0.1942 | 0.1047 | 0.2915 | 2241 |

**Random effects: ~Species**

| | post.mean | l-95% CI | u-95% CI | eff.samp |
|---|---|---|---|---|
| Species | 0.0001953 | 1.182e-16 | 0.0002543 | 147.1 |

**Random effects: ~Month**

| | post.mean | l-95% CI | u-95% CI | eff.samp |
|---|---|---|---|---|
| Month | 0.0003963 | 3.883e-17 | 0.002471 | 235.2 |

**Residual: ~units**

| | post.mean | l-95% CI | u-95% CI | eff.samp |
|---|---|---|---|---|
| units | 0.1464 | 0.1353 | 0.1564 | 2894 |

| | post.mean | l-95% CI | u-95% CI | eff.samp | pMCMC | |
|---|---|---|---|---|---|---|
| (Intercept) | -0.440273 | -2.27556 | 1.46221 | 2649 | 0.664 | |
| Vegetation | 0.145845 | -0.634487 | 0.98428 | 2646 | 0.733 | |
| Elevation | 0.13756 | -0.003146 | 0.28023 | 3000 | 0.061 | . |
| Latitude | -0.217954 | -0.688851 | 0.224974 | 2784 | 0.341 | |
| Log.Body.mass | 0.852296 | -1.10739 | 2.8823 | 2830 | 0.41 | |
| Vegetation : Elevation | -0.027221 | -0.075204 | 0.026206 | 3000 | 0.309 | |
| Vegetation : Latitude | 0.033593 | -0.156598 | 0.198329 | 3000 | 0.704 | |
| Elevation : Latitude | 0.00499 | -0.038304 | 0.055136 | 3000 | 0.835 | |
| Latitude : Log.Body.mass | 0.133748 | -0.048315 | 0.308098 | 3042 | 0.135 | |
| Elevation : Log.Body.mass | -0.040614 | -0.103738 | 0.029455 | 3000 | 0.221 | |
| Vegetation : Log.Body.mass | -0.240393 | -1.17763 | 0.716381 | 2687 | 0.616 | |

**Signif. codes**: 0 ‘***’ 0.001 ‘**’ 0.01 ‘*’ 0.05 ‘.’ 0.1 ‘ ’ 1

**Table S11. Summary model of number of blue spots in species with at least 15 observations** . **Post.mean**: posterior mean; **l-95% CI**: lower 95% credible intervals; **u-95% CI**: upper 95% credible intervals; **eff.samp**: effective sample size.

**Random effects: ~animal**

| | post.mean | l-95% CI | u-95% CI | eff.samp |
|---|---|---|---|---|
| animal | 0.2937 | 0.1507 | 0.4581 | 189.3 |

**Random effects: ~Species**

| | post.mean | l-95% CI | u-95% CI | eff.samp |
|---|---|---|---|---|
| Species | 0.02607 | 4.298e-16 | 0.06039 | 137.6 |

**Random effects: ~Month**

| | post.mean | l-95% CI | u-95% CI | eff.samp |
|---|---|---|---|---|
| Month | 5.681e-05 | 1.144e-16 | 0.0002713 | 358.4 |

**Residual: ~units**

| | post.mean | l-95% CI | u-95% CI | eff.samp |
|---|---|---|---|---|
| units | 0.3648 | 0.3467 | 0.3833 | 3000 |

| | post.mean | l-95% CI | u-95% CI | eff.samp | pMCMC | |
|---|---|---|---|---|---|---|
| (Intercept) | -0.628188 | -1.91226 | 0.661098 | 3000 | 0.344 | |
| Vegetation | 0.287896 | -0.210864 | 0.749638 | 3000 | 0.235 | |
| Elevation | 0.259215 | 0.0954289 | 0.428794 | 3000 | 0.005 | ** |
| Latitude | -0.309932 | -0.693163 | 0.0512798 | 3000 | 0.097 | . |
| Log.Body.mass | 1.4511 | 0.203556 | 2.56315 | 3000 | 0.018 | * |
| Vegetation : Elevation | -0.0577926 | -0.113639 | -0.0007703 | 3000 | 0.048 | * |
| Vegetation : Latitude | 0.0657606 | -0.0483763 | 0.183667 | 2782 | 0.259 | |
| Elevation : Latitude | 0.0070464 | -0.0282458 | 0.0431822 | 3512 | 0.701 | |
| Latitude : Log.Body.mass | 0.127784 | -0.0745496 | 0.332091 | 2807 | 0.22 | |
| Elevation : Log.Body.mass | -0.0759652 | -0.14906 | 0.0029925 | 2362 | 0.051 | . |
| Vegetation : Log.Body.mass | -0.430075 | -0.936686 | 0.0384076 | 3000 | 0.097 | . |

**Signif. codes**: 0 ‘***’ 0.001 ‘**’ 0.01 ‘*’ 0.05 ‘.’ 0.1 ‘ ’ 1

**Table S12. Summary model of percentage area of blue spots in species with at least 15 observations**. **Post.mean**: posterior mean; **l-95% CI**: lower 95% credible intervals; **u-95% CI**: upper 95% credible intervals; **eff.samp**: effective sample size.

**Random effects: ~animal**

| | post.mean | l-95% CI | u-95% CI | eff.samp |
|---|---|---|---|---|
| animal | 0.09786 | 0.04687 | 0.1477 | 25.2 |

**Random effects: ~Species**

| | post.mean | l-95% CI | u-95% CI | eff.samp |
|---|---|---|---|---|
| Species | 0.003716 | 1.172e-16 | 0.01527 | 18.8 |

**Random effects: ~Month**

| | post.mean | l-95% CI | u-95% CI | eff.samp |
|---|---|---|---|---|
| Month | 3.223e-05 | 4.343e-17 | 0.0001578 | 379.2 |

**Residual: ~units**

| | post.mean | l-95% CI | u-95% CI | eff.samp |
|---|---|---|---|---|
| units | 0.1233 | 0.1168 | 0.1296 | 2638 |

| | post.mean | l-95% CI | u-95% CI | eff.samp | pMCMC | |
|---|---|---|---|---|---|---|
| (Intercept) | -0.562738 | -1.21093 | 0.155549 | 3000 | 0.123 | |
| Vegetation | 0.226025 | -0.036172 | 0.459847 | 3000 | 0.085 | . |
| Elevation | 0.118698 | 0.022504 | 0.214479 | 3000 | 0.018 | * |
| Latitude | -0.134509 | -0.333909 | 0.084279 | 3251 | 0.212 | |
| Log.Body.mass | 1.03055 | 0.41528 | 1.66437 | 3000 | 0.001 | ** |
| Vegetation : Elevation | -0.026775 | -0.062227 | 0.00408 | 2807 | 0.118 | |
| Vegetation : Latitude | 0.02262 | -0.046232 | 0.086103 | 2756 | 0.495 | |
| Elevation : Latitude | 0.004459 | -0.017213 | 0.025788 | 3000 | 0.708 | |
| Latitude : Log.Body.mass | 0.064381 | -0.046647 | 0.179192 | 2574 | 0.265 | |
| Elevation : Log.Body.mass | -0.036401 | -0.079833 | 0.00638 | 3000 | 0.101 | |
| Vegetation : Log.Body.mass | -0.30527 | -0.557125 | -0.039851 | 3000 | 0.025 | * |

**Signif. codes**: 0 ‘***’ 0.001 ‘**’ 0.01 ‘*’ 0.05 ‘.’ 0.1 ‘ ’ 1

**Table S13. Summary model of number of blue spots in species with at least 20 observations**. **Post.mean**: posterior mean; **l-95% CI**: lower 95% credible intervals; **u-95% CI**: upper 95% credible intervals; **eff.samp**: effective sample size.

**Random effects: ~animal**

| | post.mean | l-95% CI | u-95% CI | eff.samp |
|---|---|---|---|---|
| animal | 0.3358 | 0.1715 | 0.5109 | 106.2 |

**Random effects: ~Species**

| | post.mean | l-95% CI | u-95% CI | eff.samp |
|---|---|---|---|---|
| Species | 0.01531 | 1.811e-16 | 0.05418 | 42.6 |

**Random effects: ~Month**

| | post.mean | l-95% CI | u-95% CI | eff.samp |
|---|---|---|---|---|
| Month | 4.439e-05 | 1.069e-16 | 0.0002051 | 310.6 |

**Residual: ~units**

| | post.mean | l-95% CI | u-95% CI | eff.samp |
|---|---|---|---|---|
| units | 0.371 | 0.3532 | 0.391 | 3000 |

| | post.mean | l-95% CI | u-95% CI | eff.samp | pMCMC | |
|---|---|---|---|---|---|---|
| (Intercept) | -0.480867 | -1.83542 | 0.99954 | 3000 | 0.498 | |
| Vegetation | 0.224094 | -0.306841 | 0.698752 | 3000 | 0.393 | |
| Elevation | 0.204215 | 0.011454 | 0.381318 | 3000 | 0.029 | * |
| Latitude | -0.280989 | -0.663564 | 0.107545 | 3261 | 0.144 | |
| Log.Body.mass | 1.42031 | 0.055162 | 2.593 | 3000 | 0.036 | * |
| Vegetation : Elevation | -0.038509 | -0.100368 | 0.023804 | 3000 | 0.231 | |
| Vegetation : Latitude | 0.049395 | -0.066022 | 0.161084 | 2791 | 0.421 | |
| Elevation : Latitude | 0.008881 | -0.029474 | 0.045361 | 3278 | 0.636 | |
| Latitude : Log.Body.mass | 0.131173 | -0.089469 | 0.349253 | 1680 | 0.243 | |
| Elevation : Log.Body.mass | -0.072003 | -0.148343 | 0.004558 | 2649 | 0.065 | . |
| Vegetation : Log.Body.mass | -0.416104 | -0.896489 | 0.15756 | 3000 | 0.133 | |

**Signif. codes**: 0 ‘***’ 0.001 ‘**’ 0.01 ‘*’ 0.05 ‘.’ 0.1 ‘ ’ 1

**Table S14. Summary model of percentage area of blue spots in species with at least 20 observations**. **Post.mean**: posterior mean; **l-95% CI**: lower 95% credible intervals; **u-95% CI**: upper 95% credible intervals; **eff.samp**: effective sample size.

**Random effects: ~animal**

| | post.mean | l-95% CI | u-95% CI | eff.samp |
|---|---|---|---|---|
| animal | 0.08889 | 0.04228 | 0.1426 | 63.8 |

**Random effects: ~Species**

| | post.mean | l-95% CI | u-95% CI | eff.samp |
|---|---|---|---|---|
| Species | 0.007891 | 2.906e-14 | 0.02022 | 52.4 |

**Random effects: ~Month**

| | post.mean | l-95% CI | u-95% CI | eff.samp |
|---|---|---|---|---|
| Month | 1.3e-05 | 7.594e-17 | 3.284e-05 | 501.6 |

**Residual: ~units**

| | post.mean | l-95% CI | u-95% CI | eff.samp |
|---|---|---|---|---|
| units | 0.1266 | 0.1205 | 0.1334 | 3000 |

| | post.mean | l-95% CI | u-95% CI | eff.samp | pMCMC | |
|---|---|---|---|---|---|---|
| (Intercept) | -0.530089 | -1.31095 | 0.201012 | 3000 | 0.173 | |
| Vegetation | 0.212635 | -0.062485 | 0.492322 | 3000 | 0.139 | |
| Elevation | 0.096917 | -0.008766 | 0.198446 | 3000 | 0.069 | . |
| Latitude | -0.126004 | -0.345386 | 0.092957 | 3000 | 0.268 | |
| Log.Body.mass | 1.04548 | 0.322074 | 1.69616 | 3000 | 0.003 | ** |
| Vegetation : Elevation | -0.017693 | -0.052437 | 0.016883 | 3000 | 0.325 | |
| Vegetation : Latitude | 0.021943 | -0.045434 | 0.089485 | 3000 | 0.525 | |
| Elevation : Latitude | 0.005273 | -0.017263 | 0.026249 | 3000 | 0.626 | |
| Latitude : Log.Body.mass | 0.055513 | -0.066859 | 0.182892 | 3000 | 0.377 | |
| Elevation : Log.Body.mass | -0.038013 | -0.086715 | 0.005445 | 3000 | 0.112 | |
| Vegetation : Log.Body.mass | -0.313753 | -0.591305 | -0.016225 | 3000 | 0.037 | * |

**Signif. codes**: 0 ‘***’ 0.001 ‘**’ 0.01 ‘*’ 0.05 ‘.’ 0.1 ‘ ’ 1

**Table S15. Top 10 highest individual elevation records**. The highest-elevation records in this study are confined to Lacertini.

| Rank | Species | Subfamily | Elevation (m) |
|---|---|---|---|
| **1** | *Darevskia daghestanica* | Lacertini | 3428 |
| **2** | *Darevskia rudis* | Lacertini | 3305 |
| **3** | *Takydromus hsuehshanensis* | Lacertini | 3139 |
| **4** | *Takydromus hsuehshanensis* | Lacertini | 3139 |
| **5** | *Takydromus hsuehshanensis* | Lacertini | 3139 |
| **6** | *Darevskia caucasica* | Lacertini | 3077 |
| **7** | *Takydromus hsuehshanensis* | Lacertini | 3050 |
| **8** | *Takydromus hsuehshanensis* | Lacertini | 3050 |
| **9** | *Takydromus hsuehshanensis* | Lacertini | 3036 |
| **10** | *Takydromus hsuehshanensis* | Lacertini | 3036 |

#### ***Supplementary References***


Speybroeck, Jeroen., Beukema, Wouter., Bok, Bobby., Van der Voort, Jan. and Velikov, Ilian. 2016. Field guide to the amphibians and reptiles of Britain and Europe. - Bloomsbury, London, UK: 432

Žagar, A., Osojnik, N., Carretero, M. A. and Vrezec, A. 2012. Quantifying the intersexual and interspecific morphometric variation in two resembling sympatric lacertids: *Iberolacerta horvathi* and *Podarcis muralis*. Acta Herpetol. 7: 29–39.
